# mitoCollab: a collaborative platform for proofreading mitochondria in volume electron microscopy with AI assistance

**DOI:** 10.64898/2026.12.18.775222

**Authors:** Boyu Shen, Peng Liu, Adam Gohain, Mingyang Wei, Peter Ho, Vincent Vo, Howie Lin, Richard Li, Rui-han Ji, Daniel Zsiga, Kanchan Sadashiv Deore, Donglai Wei

## Abstract

Quantitative analysis of mitochondria in volume electron microscopy (EM) needs an accurate 3D label for every mitochondrion. Automatic segmentation still makes many errors on mitochondria with complex shapes or close contacts, so the labels must be proofread by people. Because a dataset can span many volumes, each holding thousands of mitochondria, this work is often shared by a team, which then needs to know who corrected each volume, which version was reviewed, and which labels can be trusted. However, tools built for mitochondria offer little support for team proofreading. Most tools that do support it edit other kinds of labels, such as connections between neurons or labels on 2D slices, and those that edit voxel labels directly do not provide an explicit step in which a reviewer approves or returns each submission. To fill this gap, we present mitoCollab, a web platform for team proofreading of mitochondria. A manager assigns each volume to one annotator, and every submission is saved as an immutable snapshot. The manager then approves it or returns it with comments on specific mitochondria, and only an approved snapshot becomes the official label. Annotators correct mitochondria in 3D, mark each one as verified once it is checked, and can raise uncertain objects as hard cases for team discussion. The Segment Anything Model (SAM) can propose a mask on one plane or propagate it along z, but its output stays a preview until it is accepted, and then follows the same review path as manual edits. In our lab, two managers and six annotators have used mitoCollab to proofread about 80 proofread ab cerebellum volumes of 2048 × 2048 × 256 voxels. It runs locally with Docker and is available at https://github.com/BoyuShen2004/MitoCollab under the GNU General Public License, version 3 or later, with a reproducible example on public data.

## Introduction

The shape of mitochondria is closely tied to how a cell produces energy [1], and volume electron microscopy (EM) shows their 3D structure at nanometer scale. To analyze mitochondrial morphology quantitatively, researchers need an accurate voxel-level 3D label for each mitochondrion. Automatic segmentation gives a first result, but existing methods still make substantial errors on mitochondria with complex shapes or close contacts with their neighbors [2, 3], so reliable labels need extensive manual proofreading. The amount of this work is large. The two 30 µm cubic volumes in MitoEM hold nearly 40,000 instances [2], and in a recent study, automatic segmentation of a single mouse brainstem volume produced about one million mitochondria before proofreading [4]. At this scale, proofreading is no longer the work of one person but of a team.

Once proofreading is shared, correct labels alone are not enough. Without a record of who changed what and which version was reviewed, a dataset may contain many good corrections and still leave unclear which labels can be trusted.

Reliable team proofreading of mitochondria faces two challenges, one at the level of the team and one at the level of single mitochondria.

### C1 Team collaboration

When the work is shared among several annotators and checked by reviewers, the team needs to know who owns each volume and which version is under review or final, and reviewers need a way to point to one mitochondrion among thousands. In addition, annotators differ in experience, and those with less experience may be unsure whether an object is a mitochondrion at all, so the team needs a shared place to discuss such cases. Finally, this collaboration has to fit how labs work in practice, where data and compute often stay on local machines.

### C2 Object-level correction with AI assistance

Even within a well-organized team, correcting the labels of each volume is difficult. A single volume holds thousands of small mitochondria that often cluster and touch, and many automatic errors occur at these contacts. Because morphology analysis depends on the boundary of each mitochondrion, these errors have to be found and corrected one object at a time. Interactive AI tools can speed up this work, but they make errors too, and propagation across slices can carry an error from one slice into the next. AI output therefore has to stay under the annotator’s control until a person checks and accepts it.

Existing tools address parts of these challenges (Table 1). Tools built for mitochondria, such as MitoNet [5] with its napari plugin empanada and MitoSeg [6], focus on automatic segmentation and offer limited support for team proofreading.

**Table 1.**
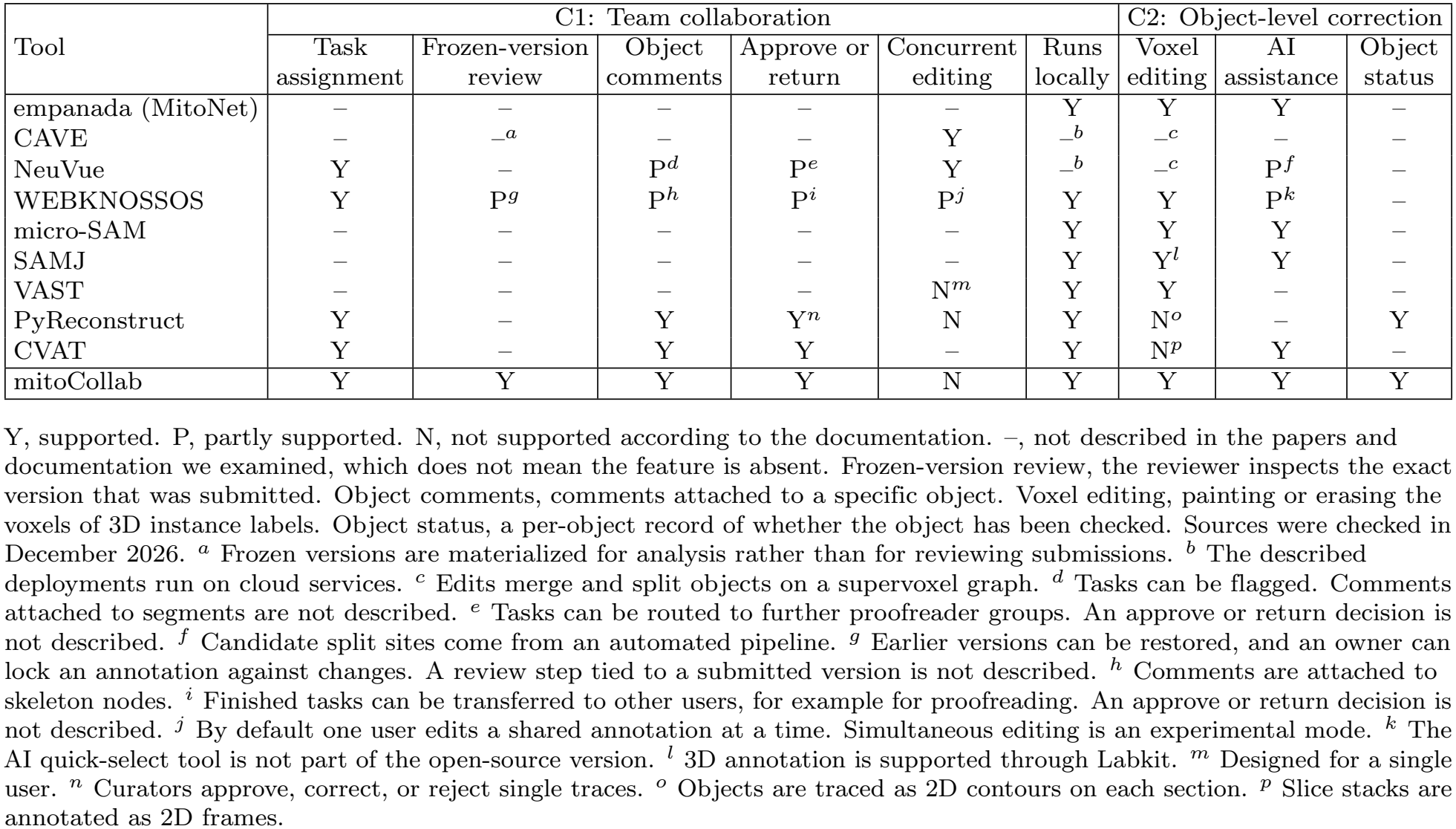
Features related to team proofreading in mitoCollab and related tools.

For team proofreading, the most mature tools come from neuron reconstruction. CAVE [7] and NeuVue [8] support proofreading by many users, and NeuVue adds task queues and routing of tasks between groups of proofreaders. However, their edits merge and split objects on a supervoxel graph. Mitochondria need such corrections too, but correcting the boundary of a single mitochondrion also requires editing its voxels, which these systems do not describe. In addition, their described deployments run on cloud services. WEBKNOSSOS [9] offers voxel-level tools in the browser together with task management. It also keeps a version history of each annotation and lets an owner lock an annotation against changes, but its documentation does not describe a review decision that is tied to a submitted version. Jiang et al. [4] used WEBKNOSSOS to assign automatically segmented mitochondria to their host cells, which groups instances by cell rather than correcting their shapes, and the authors leave the interactive correction of false splits and merges to future work.

Other annotation tools cover different parts of the work. micro-SAM [10] and SAMJ [11] bring the Segment Anything Model (SAM) [12] into napari and Fiji but do not describe collaboration or review, and VAST [13], a desktop program for manual annotation and proofreading, was designed for a single user. Review workflows exist for 2D annotation. PyReconstruct [14] lets curators approve, correct, or reject traces and discuss flagged items, and CVAT [15] moves each job through annotation, validation, and acceptance stages. However, PyReconstruct stores 2D contours on each section, and CVAT handles a slice stack as a series of 2D images. In short, team tools either edit other kinds of labels, such as connections between neurons or labels on 2D slices, or do not provide an explicit step in which a reviewer approves or returns each submission, while tools built for mitochondria and interactive AI tools offer little support for team work.

Therefore, no tool we examined combines a reviewed team workflow with AI-assisted correction of single mitochondria in 3D.

To fill this gap, we developed mitoCollab, a web platform for team proofreading of mitochondria. This paper makes three contributions.

1. **A team workflow from assignment to approval (C1).** A manager assigns each volume to one annotator, and every submission is saved as an immutable snapshot. The manager then approves the snapshot or returns it with comments attached to specific mitochondria, and a review comment takes the annotator straight to that mitochondrion. Only an approved snapshot becomes the official label. Annotators who are unsure about an object can also raise it as a hard case, which the team discusses in a shared thread.
2. **Object-level correction with AI assistance (C2).** Within each task, every mitochondrion is a separate 3D voxel label, which annotators inspect, correct, and mark as verified across the whole volume with tools aimed at common mitochondrial errors. SAM 2.1 [16] can assist with masks on one plane or along z, but its output stays a preview until the annotator accepts it.
3. **An open-source platform that runs locally.** It is deployed with Docker, so data and compute stay within the lab, and it comes with a reproducible example on public data.

### Design and implementation

#### Overview

The platform organizes the work into a fixed workflow (Fig 1A), and within it treats each mitochondrion as a separate instance that can be edited, verified, and discussed on its own. A requester registers a project and its data, which are divided into volumes. A manager assigns each volume as one task to one annotator, who edits it in the browser by hand or with AI assistance and then submits it. The manager reviews the submission, and only an approved submission becomes the official label.

**Fig 1.**
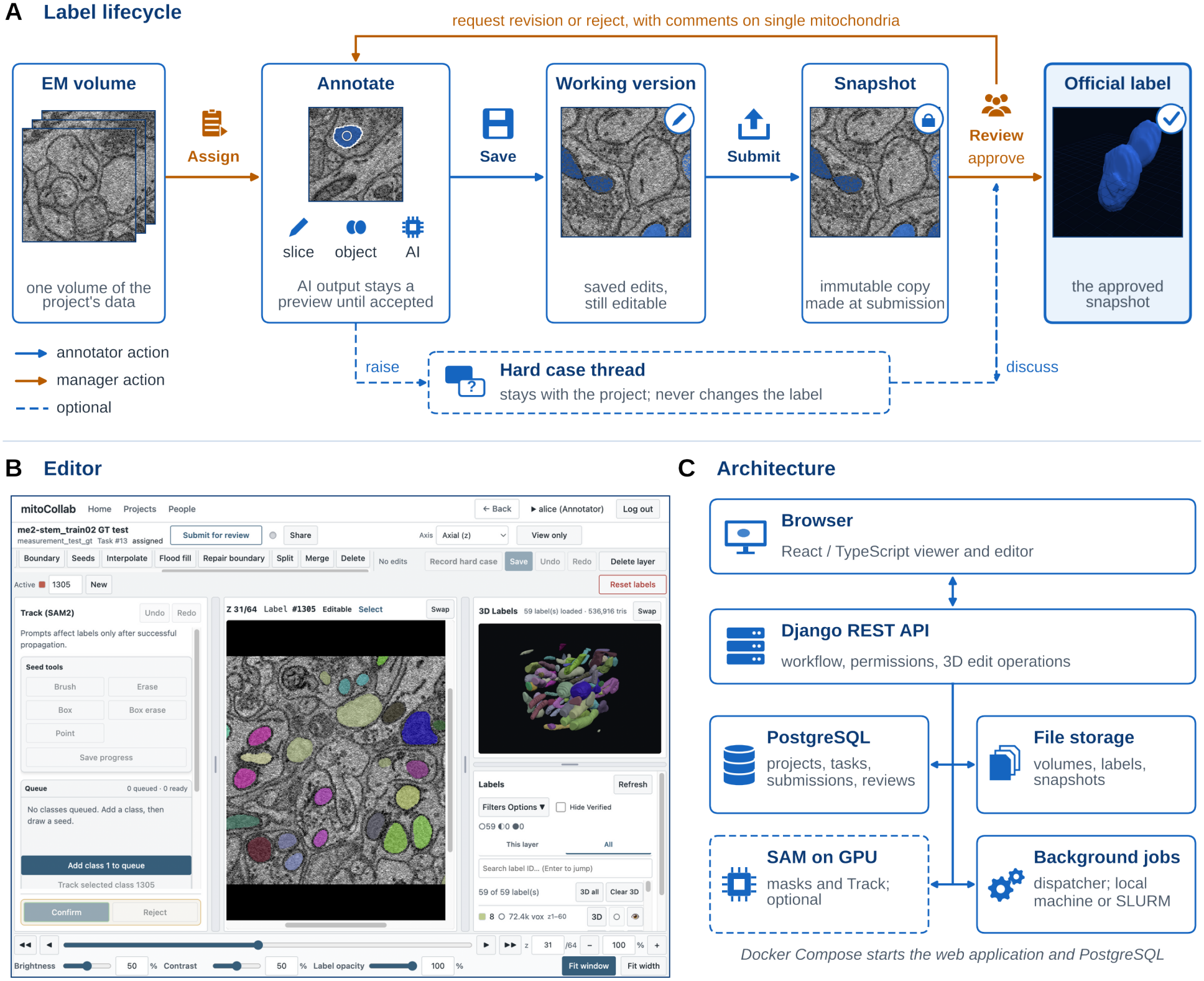
Overview of mitoCollab. A: The label lifecycle. A manager assigns each volume to one annotator, who edits it by hand or with AI and saves the edits to the working version. AI output stays a preview until the annotator accepts it. Submission copies the working version into an immutable snapshot. The manager then approves the snapshot as the official label, or requests a revision or rejects it with comments on single mitochondria, which returns the task to the annotator. Uncertain objects can be raised as hard cases and discussed in a thread, which never changes the label. Blue and orange arrows mark the actions of the annotator and the manager, and dashed lines and boxes mark optional parts in A and C. B: The editor with the volume viewer, the Track panel, the 3D view, and the label list. C: The software architecture. SAM 2.1 runs on a GPU and is optional.

mitoCollab is a web application with a React and TypeScript frontend and a Django backend (Fig 1C). Projects, tasks, submissions, and review records are stored in PostgreSQL, and volume data are kept as files. Interactive SAM 2.1 [16] inference runs on a GPU through its own path, separate from longer background jobs, which run on the local machine or on a SLURM [17] cluster.

#### A team workflow from assignment to approval

The work is shared among several people, so the team needs clear ownership and stable versions, feedback that points to a specific mitochondrion in a specific submission, and a place to discuss objects that annotators are unsure about (**C1**).

##### Dividing the work

A manager adds annotators to the project’s working team and assigns each volume to one of them as a task. A volume is owned by one annotator at a time, although a task can be transferred to another annotator. This keeps responsibility clear and avoids conflicting edits, but it also makes the volume the unit of work, so a mitochondrion that crosses a volume boundary receives a different ID in each volume. The repository also includes an offline tool that joins such objects across volume boundaries, but this tool is not evaluated here, and all results in this paper refer to single volumes. The platform records the time spent actively working on each task, and the project page shows managers the progress of the project and each annotator’s workload.

##### Submission and review

Each task has a working version that holds the annotator’s saved edits. When the annotator submits it, the platform copies it into a snapshot that cannot be changed, so later edits do not change what the manager approves. The manager inspects the snapshot itself in a read-only view (Fig 2A), which also shows the state of each mitochondrion at submission, and can open the current working version separately. The platform does not yet highlight what changed since the previous round, so the manager has to locate and check changes by eye. The manager can then approve and close the task, approve and keep it open for another round, request a revision, or reject the submission. Only an approval turns the snapshot into the official label, and the other two decisions return the task to the annotator and leave the official label unchanged. The task page, which the annotator and the manager share, lists the assignment, each submission round, and each review decision in time order (Fig 2B). Approval fixes which version is official, but it does not by itself guarantee that every mitochondrion is correct.

**Fig 2.**
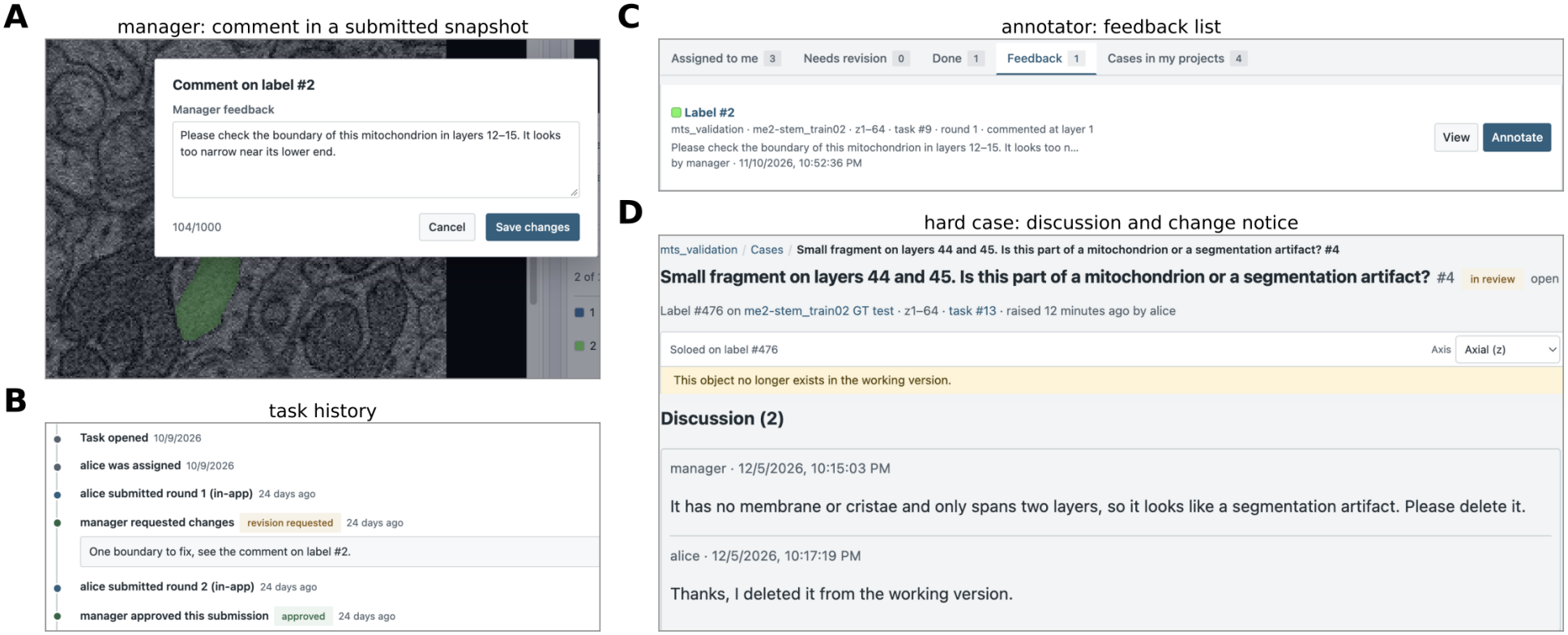
Team review in mitoCollab (C1). A: The manager comments on one mitochondrion in a submitted snapshot, which is read-only. B: The task history with two submission rounds, a revision request, and the approval. C: The comment in the annotator’s feedback list. D: A hard case raised on a small fragment. The thread records the discussion, and the notice shows that the fragment was later deleted from the working version.

##### Feedback on single mitochondria

A single overall comment does not tell the annotator which mitochondrion to fix. When viewing a submission, the manager can therefore right-click a mitochondrion and leave a comment on it. The comment records the submission round, the mitochondrion ID, the axis, and the 3D position (Fig 2A). From the feedback list (Fig 2C), the annotator can view the comment in the snapshot of that round, at the recorded position with the mitochondrion shown alone, or open the same position in the working version to fix it. Because the working version may have changed since then, the platform warns the annotator when the mitochondrion no longer exists there or its voxel count has changed by more than 20%. The annotator fixes the issue and submits a new round, and the manager reviews again until the work is approved.

##### Hard cases

Some objects are hard to judge, especially for less experienced annotators. Instead of guessing, the annotator can record such an object as a hard case with a category and a note, and opening the case later returns to the object with it shown alone. Each case has its own discussion thread, which all project members can read and reply to. Open cases also appear on each manager’s home page, so a manager can join the discussion and make the final call. Once the question is settled, the creator or a manager marks the case as resolved. Unlike a review comment, which belongs to one submission round, a hard case stays with the project, and neither one changes the label. Because the object may be edited while the case is still open, the case also records the object’s voxel count and bounding box, and the platform warns when the object has later been removed or has changed substantially (Fig 2D).

##### Deployment

The workflow also has to fit how labs work in practice, where data often stay on local servers and hardware differs. The platform is therefore deployed with Docker Compose, which starts the web application and a PostgreSQL database. Background jobs run through a separately started dispatcher. Data are stored as files on the lab’s own machines or shared storage.

#### Object-level correction with AI assistance

Within each task, the annotator corrects the volume one mitochondrion at a time, with AI output kept under the annotator’s control (**C2**). Mitochondria often cluster and touch, so many errors are hard to see on a single slice. For this reason, proofreading is done on the whole volume rather than on single slices or small crops. The viewer loads the full volume in the browser in chunks or as a multi-resolution pyramid. Users can switch between the z, y, and x axes and view a selected mitochondrion in 3D together with its nearby mitochondria, to check whether it is continuous and correctly separated from its neighbors (Fig 1B). Each mitochondrion has its own ID, and users can select it, hide it, display it alone, or jump to it by typing its ID.

The editing tools are built around common errors in mitochondrial segmentation.

- **Two touching mitochondria labeled as one.** Split separates them based on 3D connectivity. When they touch, the user places one seed in each and either separates them with a 3D watershed [18] (Fig 3A) or compares several candidate splits in a 3D preview before applying one.
- **One mitochondrion with two IDs.** Merge joins them into one ID.
- **Wrong or missing boundaries.** They are corrected with the brush, eraser, flood fill, and interpolation between slices. Where two mitochondria touch, Repair boundary proposes which pixels in a small box should move from one ID to the other, based on the local EM contrast and the labels on neighboring slices, and the annotator accepts or cancels the proposal.
- **False objects.** The whole object can be deleted from the volume.

**Fig 3.**
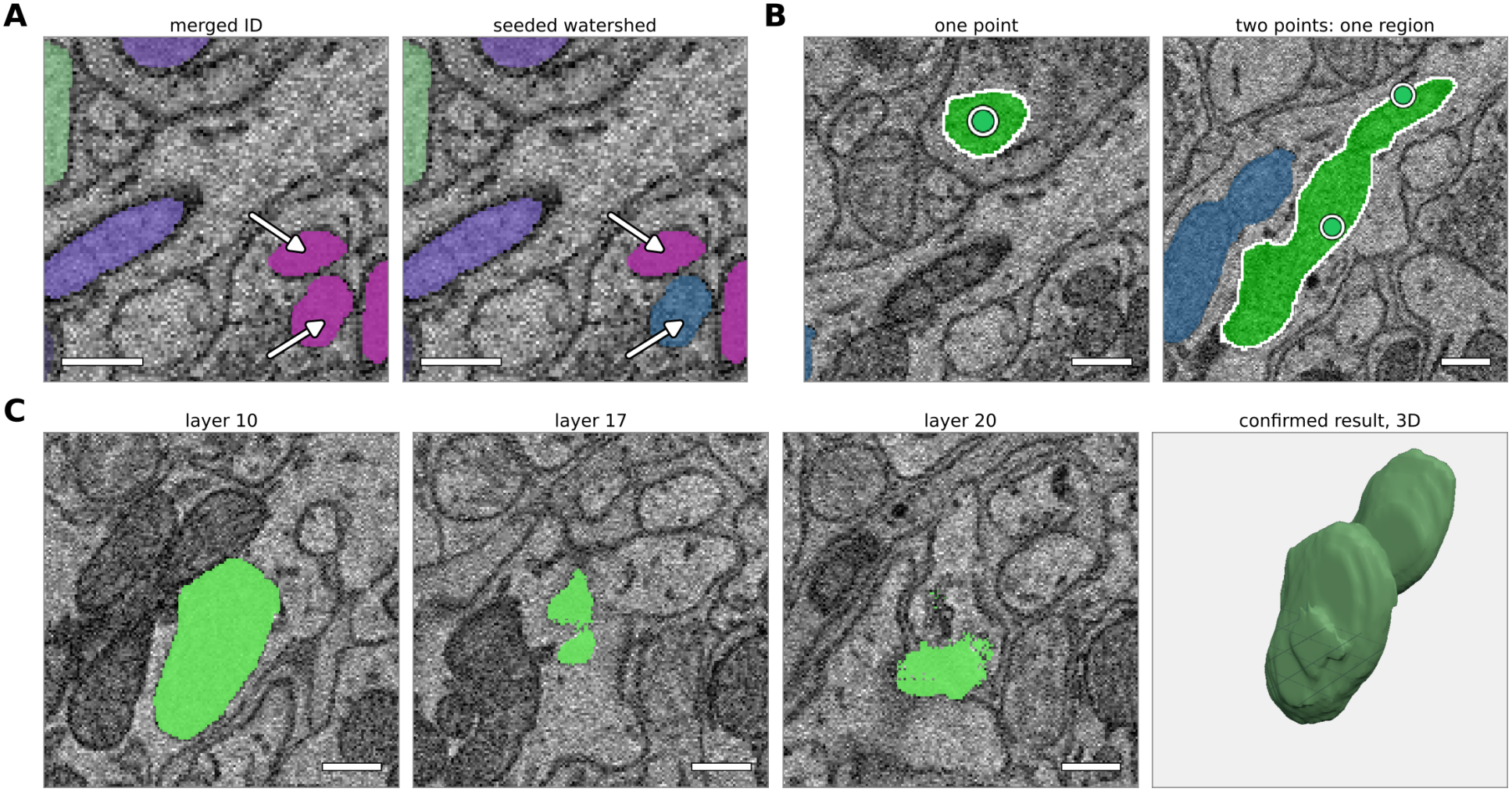
Object-level correction with AI assistance (C2). A: A false merge where two neighboring mitochondria share one ID (left, arrows), and the result after one seed in each and a 3D watershed (right). B: SAM 2.1 masks on a single plane, from one point on one mitochondrion and from two points on neighboring mitochondria. The two points give one region covering both, so this merge comes from the prompt and is cancelled while it is still a preview. C: The Track preview on layers 10, 17, and 20. The mitochondrion ends near layer 15, but the preview continues past it and breaks into pieces. The last panel shows the confirmed result in 3D after Track was run again over layers 1 to 15. All examples in Figs 1–3 use the 64 *×* 256 *×* 256 voxel crop from the Stem subset of MitoEM 2.0 [19]. Scale bars, 200 nm.

Unlike the brush and eraser, which work on one slice, Merge, Split, the seeded watershed, and Delete act on a whole mitochondrion in 3D. These operations are computed on the server, and their results come back to the browser as unsaved edits, so the annotator can check them and undo them if needed. Edits reach the working version only when they are saved, and the editor also tries to save automatically every 30 seconds. Each save is checked against the current version, so edits made on an outdated copy cannot overwrite newer work.

AI is called only when the annotator asks for it, and its output is shown as a preview before it becomes part of the label. AI is also optional. Without a GPU, SAM and Track are unavailable, while manual annotation and the team workflow work as usual.

##### Masks on a single plane

The annotator gives point or box prompts on a mitochondrion, and the platform runs SAM 2.1 Hiera Large on the current plane and shows the predicted mask as a transparent preview (Fig 3B). The annotator then accepts or cancels it. Like a manual change, an accepted mask is an unsaved edit that the annotator still checks, corrects with manual tools if needed, and saves.

##### Propagation along z (Track)

A mitochondrion usually spans many slices, and creating a mask on each one is slow. Track treats the z slices as frames of a video and uses SAM 2 video propagation [16] to carry the annotator’s seeds to other slices. The annotator creates a new ID for each mitochondrion, draws seeds on one or more slices, and sets the start and end slice. Propagation runs in both directions from the seeds, and several mitochondria can be queued and propagated together. By default, Track only writes into empty voxels. The result comes back as one preview, which the annotator checks slice by slice. Confirm keeps the result, and Reject restores the slices to their state before propagation (Fig 3C).

Neither kind of AI result becomes an official label directly. Both follow the same path as manual edits, through saving, submission, and review by a manager. The platform also records how each mitochondrion was created, such as by AI, Track, split, watershed, or manual editing.

To track progress, each mitochondrion has one of three states. Mitochondria in the initial labels start as *proposed*, and so do new mitochondria created by SAM, Track, Split, or watershed. Here, proposed means that the mitochondrion has not yet been checked by the annotator, not that an AI preview is waiting to be accepted. A new mitochondrion drawn by hand starts as *edited*, and a manual edit also turns a proposed mitochondrion into an edited one. When the annotator confirms that a mitochondrion is correct, it becomes *verified*, and it is then protected from later edits until the annotator unverifies it. Verification records the annotator’s own progress on single mitochondria and is not required for submission. It is also separate from approval, the manager’s decision on a whole submission.

##### Extensions

Different projects need different analyses, so research tools are added as extensions on a separate page of each project rather than to the core workflow. The current release includes one extension, Measurements, which computes the volume and skeleton length [20] of each mitochondrion from the official label or the saved working version as a background job, without changing any labels.

## Results

The platform is in use in our lab on a cerebellum dataset of 114 volumes of 2048 *×* 2048 *×* 256 voxels, in which the team proofreads the mitochondria inside Purkinje cells. Two managers and six annotators work on it, starting from automatic segmentation, and have proofread about 80 volumes since August 2026.

Annotators raised 50 hard cases on the platform, most asking whether an object is a mitochondrion, whether it lies inside a Purkinje cell, or whether touching objects should be merged. They also note uncertain objects in their own work journals or a shared datasheet, ask one another, or consult an internal handbook on identifying organelles, and the team later asks the researcher who provided the data. Review has lagged behind proofreading. So far, managers have approved four volumes and returned three for revision, for example because many mitochondria had not been marked as verified.

To show the workflow step by step, we also ran one small volume through the platform from assignment to approval (Figs 2 and 3), using the release archived with this article (S1 File). The data are a 64 *×* 256 *×* 256 voxel crop from the Stem subset of MitoEM 2.0 [19], imaged with serial block-face scanning electron microscopy [21] in mouse brainstem tissue at 30 *×* 8 *×* 8 nm. The crop was registered twice, once without labels for annotation from scratch, and once with its ground-truth labels for correcting an error already in the label.

First, a manager assigned the unlabeled volume to one annotator. A single click on a mitochondrion gave a SAM 2.1 [16] mask that followed its boundary, while a prompt that covered two neighboring mitochondria as one region was cancelled while it was still a preview (Fig 3B). The annotator then seeded one mitochondrion on layer 1 and ran Track over layers 1 to 20. The mitochondrion ends near layer 15, but the preview continued past it, broke into pieces on layer 17, and reached a region outside any mitochondrion by layer 20 (Fig 3C). The annotator rejected this result, ran Track again over layers 1 to 15, and confirmed and saved the new result, which covers about 29,000 voxels. In both cases, the preview let the annotator discard the AI output before it reached the label.

In addition, we merged two neighboring mitochondria in the ground-truth copy into one ID. Unlike the merge in the SAM example, this error is already in the label, so it has to be corrected rather than cancelled. One seed in each mitochondrion and a 3D watershed split them back into two IDs (Fig 3A). On the same copy, the annotator raised a small fragment as a hard case. In the discussion thread, the manager judged it to be a segmentation artifact, and after the annotator deleted it, the case showed that the object no longer exists in the working version (Fig 2D).

Finally, the annotator submitted the first task, and the manager opened the submission, right-clicked the tracked mitochondrion, asked the annotator to check its lower boundary, and requested a revision (Fig 2A). The comment recorded the round, the mitochondrion ID, and the layer. From the feedback list (Fig 2C), the annotator returned directly to that mitochondrion, fixed it, and submitted a second round, which the manager approved as the official label (Fig 2B).

## Availability and future directions

The source code, installation instructions, and user documentation of mitoCollab are available at https://github.com/BoyuShen2004/MitoCollab under the GNU General Public License, version 3 or later. The version described here is release v1.2.0 (commit `e6aed55`). An archived copy of this release is provided as S1 File, together with the crop used in the example and the steps to deploy the platform with Docker Compose, register the crop, and repeat the workflow. The crop comes from MitoEM 2.0 [19], which is released under the CC BY 4.0 license [22].

The current release has some limitations. Each approval stores the official label as a separate file in an approved folder within the project’s data directory, and these files cannot yet be downloaded from the web interface. In addition, review still depends on the manager finding changes by eye, because the platform does not yet highlight what changed between submission rounds. Finally, because each volume has one owner at a time, large datasets have to be split into several volumes before the work can be shared.

We plan to extend the platform in several directions. First, we will evaluate the team workflow in more depth, including the time that annotators and reviewers spend, how often feedback leads to corrections, label quality against reference labels agreed on by several experts, and the reliability of derived measurements where they are biologically meaningful. Second, we will make review more efficient, for example by highlighting the mitochondria that changed since the previous round. Third, we will apply the platform to more tissues and imaging conditions and add more extensions.

## Supporting information

**S1 File. Archived software release.** Source code, license, user documentation, and the MitoEM 2.0 crop used in the Results with instructions to register it and repeat the example, for the release of mitoCollab described in this paper.

